# Study of Loss Functions in Deep Learning Based Nuclei Segmentation of Chromatin-Sensitive Partial Wave Spectroscopic Microscopy Images

**DOI:** 10.64898/2026.12.18.775392

**Authors:** Md Shahin Alom, Sanjaya Poudel, Juntong Jing, Vadim Backman, Sunil Kumar Gaire

## Abstract

**Background:** Chromatin-sensitive partial wave spectroscopic (csPWS) microscopy is a label-free imaging technique that uses spectroscopic information to analyze nanoscale variations in macromolecular mass density of cellular components without exogenous fluorescent labeling. This enables investigation of nuclear chromatin organization and its relationship to transcriptional state and carcinogenesis. Accurate nuclei segmentation is essential for isolating nuclear regions for quantitative analysis, particularly near the nuclear periphery, where contour placement affects measurements. However, low nucleus-cytoplasm contrast, heterogeneous intensity, and ambiguous boundaries make nuclei segmentation of csPWS images extremely challenging. Modern deep-learning models primarily address these challenges through architectural improvements; however, the influence of the loss function on csPWS nuclei segmentation has not been explored. We therefore investigated whether combining complementary pixelwise, regional, and structural loss functions improves nuclear-region recovery and boundary delineation.

**Results:** We proposed a new deep learning architecture termed HGAT-Former, a hybrid attention-Transformer UNet for csPWS image nuclei segmentation, and evaluated eleven loss configurations encompassing pixelwise, region-based, compound, and structural loss functions. We introduced NC3, a contour-core consistency loss which derives nuclear-core, contour, and contour-centered transition-band targets from standard binary annotations without additional labeling. Using approximately 1,380 label-free csPWS images (about 460 fields of view, each imaged as Σ, brightfield [BF], and single-wavelength [SW] images) from three cancer cell lines (HCT116, U2OS, and A549), we compared HGAT-Former with seven segmentation based deep-learning architectures: UNet, UNet++, Res-UNet, DeepLabV3+, SE-UNet, GCT-UNet, and TransUNet. Performance was assessed using region-overlap, boundary-distance, and pixel-classification metrics. Combined Focal-Dice loss with NC3 yielded the best performance on the proposed HGAT-Former with a median intersection over union (IoU) of 0.849, Dice similarity coefficient (DSC) of 0.927, and Hausdorff distance (HD) of 3.139 μm. HGAT-Former also outperformed all seven architectures trained with the same compound loss.

**Conclusions:** Complementary pixelwise, regional, and structural supervision improved nuclei segmentation in label-free csPWS microscopy on our proposed HGAT-Former model across multiple cell lines and image types. Among all loss functions, NC3 provides annotation-efficient structural supervision and supports more accurate nuclear delineation when combined with Focal and Dice losses. These findings emphasize the importance of evaluating both overlap and boundary agreement when selecting loss functions for segmenting biological structures in label-free images.

## Background

Nuclei segmentation is a foundational step in quantitative cellular image analysis. Segmentation enables the identification and spatial localization of individual nuclei while delineating regions of interest for subsequent quantitative image analysis, including the characterization of chromatin organization, texture, intensity, and morphological features. With inaccurate segmentation, errors can therefore propagate to downstream analyses: incomplete masks exclude nuclear components, over-segmentation incorporates surrounding structures, and inaccurate contours alter estimates of nuclear shape and peripheral organization [1–2]. Reliable delineation is particularly challenging when nuclear appearance varies, or boundaries are weak, irregular, or difficult to distinguish from neighboring cellular structures. To address these challenges, deep-learning methods have been widely adopted for nuclear segmentation across fluorescence, histology, and other microscopy modalities [3–5]. However, evaluating their performance requires attention to both foreground-region recovery and boundary agreement, since a prediction can capture most of the nuclear area while still misrepresenting its contour.

Fluorescence imaging provides high contrast for cell nuclei compared to their surroundings, making segmentation easier. However, fluorescent labeling of nuclei requires additional sample preparation that increases experimental cost, acquisition time, and can perturb cellular processes [6]; fluorescence imaging can also introduce photobleaching and phototoxicity. These considerations are particularly relevant to live-cell studies, where preserving cellular conditions is important for interpreting biological measurements. Label-free imaging instead exploits intrinsic optical contrast without requiring exogenous fluorescent markers, avoiding label-associated perturbations and photobleaching while potentially reducing phototoxicity [7]. These advantages motivate label-free imaging [6], [8]. However, the absence of nucleus-specific labeling reduces the contrast, making it challenging to distinguish nuclei from heterogeneous cellular backgrounds.

Chromatin-sensitive partial wave spectroscopic (csPWS) microscopy is a label-free optical nanosensing technique that uses spectroscopic information to probe nanoscale variations in macromolecular mass density and can investigate chromatin organization in living cell nuclei [9–10]. The technique measures the spectral variance (Σ) of backscattered light, which is sensitive to macromolecular density fluctuations at length scales of approximately 20-200 nm. This sensitivity enables investigation of chromatin packing beyond the spatial resolution of conventional optical microscopy [9][11] and has been used to quantify chromatin organization in living cells and investigate field carcinogenesis associated with lung and colorectal cancer [12–13]. Nuclear segmentation is essential to these applications because it establishes the spatial domain used for chromatin-packing analysis. Accurate contour placement is particularly important when comparing nuclear interiors with peripheral regions, where relatively small boundary displacements can change pixels contributed to the measurements [14]. Despite this dependence on nuclear delineation, csPWS images present several challenges for automated segmentation, including low nucleus-cytoplasm contrast, heterogeneous intensity, and ambiguous nuclear boundaries [15]. Additionally, nuclear appearance can vary within an image, while surrounding cellular structures may exhibit intensities similar to those of the nucleus. This makes existing manual annotation quite challenging and time-consuming: segmenting a 1024×1024-pixel image containing approximately 15-20 cells takes about 10-15 min and is subject to boundary uncertainty and annotator variability [16]. Automated methods that efficiently and accurately segment nuclear regions are needed for accurate and rapid quantitative analysis of chromatin structures.

Convolutional encoder-decoder networks, particularly UNet [17] and its variants, are widely used deep learning models for biomedical segmentation [18]. Their encoder-decoder structure combines feature extraction with spatial-resolution recovery, while skip connections [19] retain information useful for localizing anatomical and cellular boundaries. Hybrid convolutional neural network (CNN)-Transformer models additionally incorporate long-range contextual information through self-attention [20–21]. Our previous work, csPWS-seg [16], a UNet incorporating gated channel transformation attention, achieved a median intersection over union (IoU) of 0.80 and a Dice similarity coefficient (DSC) of 0.88 on HCT116 cells. A subsequent hybrid CNN-Transformer [22] model achieved median IoU/DSC values of 0.77/0.89 on HCT116 cells and 0.75/0.85 on U2OS cells. These studies established the feasibility of automated csPWS nuclei segmentation and provided complementary convolutional and transformer-based approaches. However, architectural comparisons alone do not explain how the training loss function influences the balance between foreground recovery and contour accuracy.

Loss functions play a fundamental role in network optimization by defining how prediction errors are quantified and penalized during training. However, comparative studies have shown that no single loss function consistently achieves optimal performance across all segmentation tasks [23–24]. Distribution-based loss functions, such as binary cross-entropy (BCE) and focal loss, operate at the pixel level by comparing predicted probabilities with reference labels. While BCE treats pixelwise errors uniformly, focal loss reduces the contribution of well-classified pixels, placing greater emphasis on difficult-to-classify pixels [25]. In contrast, region-based loss functions, including Dice and IoU losses, directly optimize the overlap between predicted and reference foreground regions, helping to address foreground-background class imbalance [26–29]. These loss functions offer complementary optimization roles: pixelwise losses supervise local classification, whereas overlap losses encourage agreement between the predicted and reference nuclear regions. Combining them offers a way to balance local prediction accuracy with recovery of the complete foreground region. Nevertheless, their effectiveness must be assessed empirically because improved overlap may not correspond to improved boundary localization.

One of the main limitations of overlap-based loss functions is that they do not explicitly distinguish errors according to their spatial arrangement [23,30]. For example, a shift in the nuclear boundary or contour and a small false-positive region can receive similar penalties, although they affect nuclear delineation differently. This limitation is particularly important with weak boundaries and touching or closely spaced nuclei, where a small number of incorrectly classified pixels can alter the apparent separation between structures [4]. Structural supervision addresses this problem by providing separate targets for nuclear interiors, contours, and nearby transition regions, allowing each region to receive focused supervision [31]. Rather than treating all foreground pixels as equivalent, such supervision provides spatially differentiated targets. The combination of nuclear-core and contour information with conventional pixelwise and region-based losses, as well as the separate evaluation of foreground overlap and boundary agreement, is crucial. However, these considerations have not been systematically investigated in csPWS microscopy nuclei segmentation.

To address these gaps, this work evaluates eleven loss configurations, along with the introduction of NC3, a contour-core consistency loss that derives nuclear-core, contour, and contour-centered transition-band targets from standard binary annotations. These losses were evaluated on our proposed new architecture, HGAT-Former, a hybrid attention-Transformer UNet, and on seven existing segmentation architectures: UNet [17], UNet++ [32], Res-UNet [33], DeepLabV3+ [34], SE-UNet [35], GCT-UNet [36] and TransUNet [20–21]. Therefore, the study comprises two complementary comparisons. First, we developed and trained the proposed HGAT-Former model using all eleven loss configurations while keeping the architecture and training protocol fixed to examine how the training loss influences segmentation performance. Second, we compare HGAT-Former with seven baseline architectures trained using the selected compound loss, Focal + Dice + NC3. This loss combines pixelwise classification, region-overlap, and contour-core structural penalties to guide model optimization during training. Separately, we evaluate the resulting segmentation predictions against reference annotations using complementary performance metrics: Intersection over union (IoU) and Dice similarity coefficient (DSC) quantify nuclear-region overlap, Hausdorff distance (HD) measures boundary disagreement, and sensitivity and specificity characterize pixel-level classification performance. These evaluation metrics assess the predictions rather than define the training loss, allowing improvements in nuclear-region recovery to be distinguished from improvements in contour.

Thus, the principal contributions are the development of HGAT-Former, a multi-scale hybrid and gated-attention CNN-Transformer for label-free csPWS nuclei segmentation; the extension of csPWS nuclei segmentation to three cancer cell lines (HCT116, U2OS, and the newly added A549) and three complementary csPWS image types (Σ, brightfield, and single-wavelength reflectance), with performance assessed for each cell line-image type combination; systematic comparison of eleven loss configurations for label-free csPWS nuclei segmentation; identification of an annotation-efficient structural loss function targeting nuclear interiors and boundary neighborhoods; and an evaluation across seven additional diverse segmentation architectures using complementary measures of segmentation quality.

## Methods

### Dataset and csPWS Imaging

The csPWS microscopy system is built on a commercial inverted microscope (Leica DMIRB) equipped with an electron-multiplying charge-coupled device (EMCCD) camera (Hamamatsu C9100-13) coupled to a liquid-crystal tunable filter. Spectrally resolved images of backscattered light between 500 and 700 nm with 1 nm step size are acquired, producing a hyperspectral cube I(λ,x,y) [9], [16]. From each data cube, the Σ image is computed using the spectral variation of the interference spectrum at each pixel [11], [16]. A brightfield (BF) image of the same field of view is also acquired on the same system, and a single-wavelength (SW) image at 550 nm is obtained by normalizing the 550-nm sample image by a reference image [16]. Our dataset contains approximately 460 fields of view, each represented by three complementary images (Σ, BF, and SW), yielding 1,380 label-free images at a resolution of 1024×1024 pixels. Images were obtained from three cancer cell lines: HCT116 (colorectal carcinoma), U2OS (osteosarcoma), and A549 (lung carcinoma). The dataset included 858 HCT116 images, 366 U2OS images, and the remaining images originating from A549 cells. A separate test set contained 42 images: 18 HCT116, 12 U2OS, and 12 A549 cell images.

### Ground truth annotation

Approximately 25,000 nuclei were manually delineated using PWSpy [37] or ImageJ by an experienced annotator with several years of experience in csPWS microscopy. For each field of view, the corresponding Σ, BF, and SW images were jointly inspected to identify nuclei and determine their accurate boundaries. Nuclear regions of interest (ROIs) were then drawn manually and converted into binary reference masks, with nuclear pixels assigned to the foreground and all remaining pixels assigned to the background. Nuclei were included regardless of their shape or size, including partial-boundary nuclei. All masks were then reviewed and validated by at least two independent csPWS microscopy expert users. Any discrepancies identified during validation were discussed with the original annotator, and the affected ROIs were revised. The corrected annotations were then used to generate the final reference masks for model training and evaluation. Representative images and their masks are shown in Fig. 1.

**Fig. 1.**
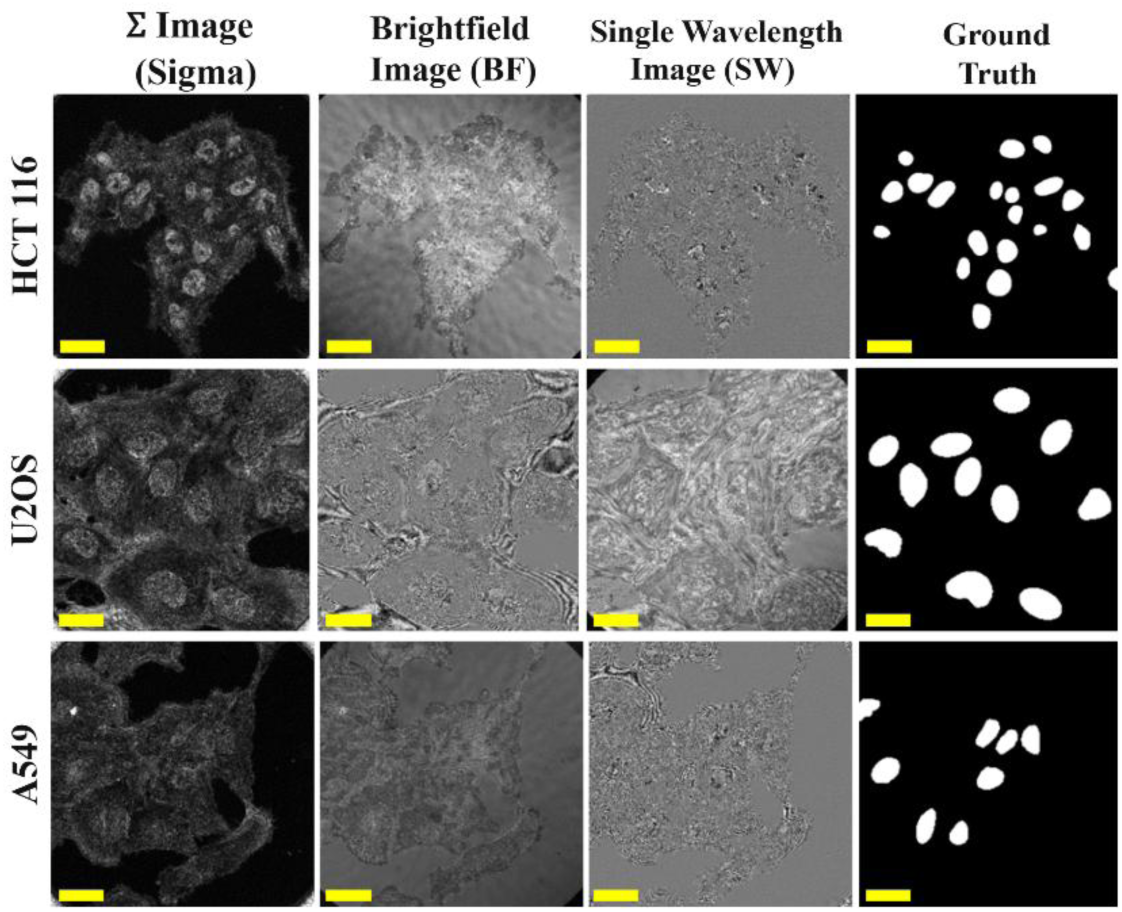
Representative csPWS images (Σ, BF, and SW) from three cell lines and their corresponding ground-truth nuclear masks (Scale bar = 20 µm).

### Preprocessing and Patch Extraction

Each 1024×1024 image is divided into four non-overlapping 512×512 patches, yielding 5,520 patches. During training, we apply random horizontal & vertical flipping and zoom with a scale factor sampled within ±5%. Identical transforms are applied to images and masks, with nearest-neighbor interpolation for masks.

NC3 losses need extra structural targets, which are derived on the fly from each binary mask *G*, so they remain aligned with the transformed mask and need no additional annotation. Three maps are computed using elliptical structuring elements *B_k_* of size *k* × *k*: a nuclear core map *C* = *G* ⊖ *B*_5_ (erosion), a contour map *C* = (*G* ⊕ *B*_3_) − (*G* ⊖ *B*_3_) (morphological gradient), and a contour-centered transition band *T* = *E* ⊕ *B*_9_ (dilation, radius 4 pixels). These are stacked with *G* into a four-channel target. Fig. 2 shows the process. During inference, each full-resolution image is divided into four 512×512 patches, predicted independently, and stitched back to 1024×1024 pixels. Probabilities are then binarized at a threshold with a range of 0.3-0.6.

**Fig. 2.**
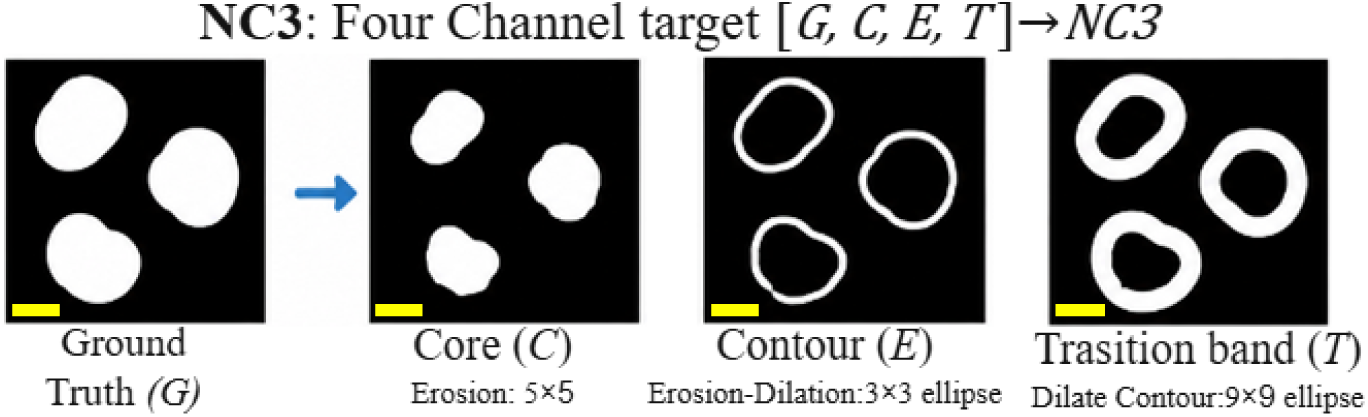
NC3 target generation: nuclear core, contour, and transition band derived from the ground-truth mask (Scale bar = 20 µm).

### Segmentation Models

We evaluated various loss functions in our proposed HGAT-Former model and on seven different deep-learning based segmentation architectures, as shown in Table 1. The first architecture group contains five widely used convolutional baselines: UNet, UNet++, Res-UNet, DeepLabV3+, and SE-UNet. The second group contains two models from our earlier csPWS studies, GCT-UNet and TransUNet. All models take a 512×512 single-channel csPWS patch as input and generate output with a 1×1 convolution followed by a sigmoid, producing a nuclear probability map. We maintain the same data partitions, augmentation, optimizer settings, and threshold-selection protocol across all models, so performance differences reflect the architecture rather than the training pipeline.

**Table 1.** Segmentation architectures evaluated in this study.

| **Group** | **Model** | **Main design feature** |
|---|---|---|
| CNN baseline | UNet | Symmetric encoder-decoder with skip connections |
| CNN baseline | UNet++ | Nested, densely connected skip pathways |
| CNN baseline | Res-UNet | Residual units in encoder and decoder |
| CNN baseline | DeepLabV3+ | Atrous spatial pyramid pooling with a light decoder |
| CNN baseline | SE-UNet | Squeeze-and-excitation channel attention in UNet blocks |
| Prior csPWS study | GCT-UNet | UNet with gated channel transformation |
| Prior csPWS study | TransUNet | CNN encoder with a Transformer encoder for global context |
| **Proposed** | **HGAT-Former** | Multi-scale dilation, hybrid attention, GCT, Transformer bottleneck, deep supervision |

### Convolutional baselines

Five convolutional baselines were included: UNet, UNet++, Res-UNet, SE-UNet, and DeepLabV3+. UNet and UNet++ were implemented following their original architectures. Res-UNet was built by adding an identity shortcut to each convolutional block of UNet. SE-UNet was built by inserting a squeeze-and-excitation (SE) block, which reweights the *C* feature channels of the SE block’s output, after each convolutional block of UNet. Because both variants share the same UNet backbone, any performance difference can be attributed to the added component. For DeepLabV3+, a lightweight four-stage convolutional encoder with 16, 32, 64, and 128 filters was implemented, followed by an atrous spatial pyramid pooling (ASPP) module with dilation rates of 6, 12, and 24 for multi-scale contextual feature extraction. A decoder subsequently combines the ASPP features with intermediate encoder features to generate full-resolution nuclear probability maps. All baseline architectures were trained using the selected Focal+Dice+NC3 loss function under the same experimental protocol as the proposed HGAT-Former.

### Models from our prior csPWS studies

GCT-UNet, introduced in our earlier work as csPWS-seg [16], extends the UNet architecture by integrating gated channel transformation (GCT) [39] into its convolutional blocks. GCT adaptively recalibrates channel responses through lightweight normalization and gating operations, enhancing the representation of low-contrast nuclear features in label-free csPWS images. In that study, GCT-UNet achieved a median IoU of 0.80 and a median DSC of 0.88 on HCT116 cells [16]. TransUNet is a hybrid CNN-Transformer architecture in which a convolutional encoder extracts local features. A Transformer encoder then operates on tokens derived from the resulting feature maps. Its self-attention mechanism captures long-range spatial dependencies across the image, and a cascaded upsampling decoder with skip connections progressively restores full spatial resolution. In our hybrid CNN-Transformer study [22], we achieved median IoU and DSC values of 0.77 and 0.89 on HCT116 cells and 0.75 and 0.85 on U2OS cells, respectively.

### Proposed HGAT-Former

#### Architecture overview

The proposed Hybrid Gated Attention-Transformer UNet, termed HGAT-Former, retains the encoder-bottleneck-decoder layout of UNet, using a four-stage encoder-decoder with 32, 64, 128, and 256 filters linked by skip connections. To address the limitations of the standard UNet, it adds five components: (i) multi-scale dilated convolutions for contextual feature extraction, [38] (ii) repeated channel recalibration through gated channel transformation (GCT), [39] (iii) a hybrid channel-spatial attention block that fuses sequential and parallel attention, [40] (iv) a Transformer bottleneck for long-range spatial reasoning, [41–42] and (v) deep supervision through auxiliary outputs [43].

Each encoder stage contains two 3×3 convolutional layers with group normalization [44], Swish activation [45], and GCT channel gating. Multi-scale dilated convolutions with dilation rates of 1, 2, 4, and 8 are incorporated in the early encoder stages to capture features at different spatial scales. Hybrid attention combines sequential and parallel channel-spatial attention branches, whose outputs are concatenated and fused using a 1×1 convolution, group normalization, and GCT gating. Each stage is linked to the matching decoder stage by a skip connection, and the deepest encoder output passes through the Transformer bottleneck. This bottleneck incorporates learnable two-dimensional positional embeddings, multi-head self-attention, and a GELU-activated multilayer perceptron, followed by hybrid attention and GCT gating. Each decoder stage performs 2×2 up-convolution, skip-feature fusion, and convolutional refinement with GCT and hybrid attention. Two auxiliary sigmoid outputs provide deep supervision during training that combats vanishing gradients and forces intermediate layers to learn highly discriminative segmentations, while the final segmentation head (a 1 × 1 convolution with sigmoid activation applied to the last decoder output) produces a single-channel probability map. Fig. 3(a) shows the full network, including the shared encoder/decoder block, Transformer bottleneck, and the GCT module, and Fig. 3(b) shows the hybrid attention block. The description of the representative convolutional block, Multi-scale dilated block, and the hybrid attention block of each encoder/decoder stage is presented below.

**Fig. 3.**
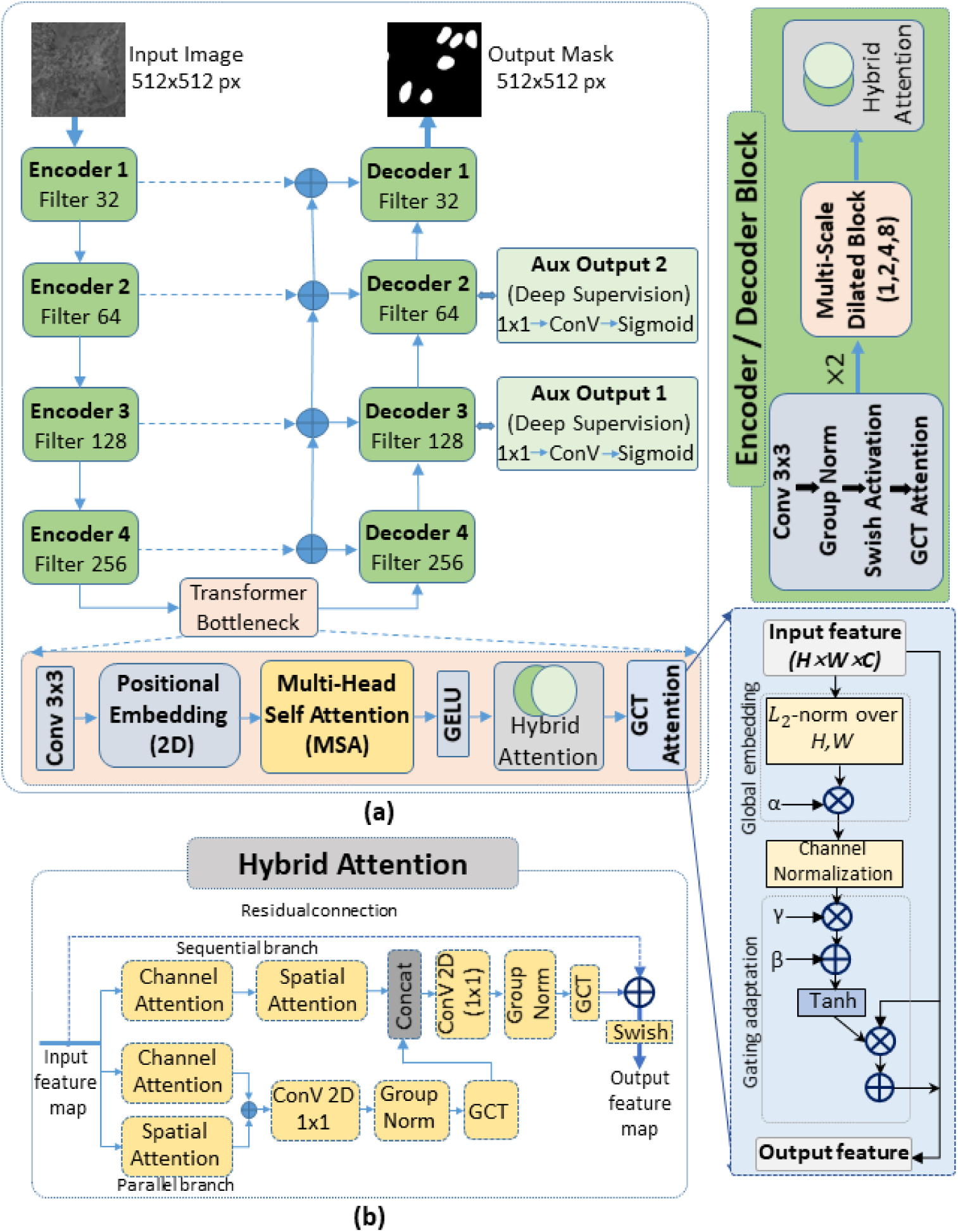
Architecture of the proposed HGAT-Former model: (a) overall four-stage encoder-decoder network, two auxiliary deep-supervision outputs, and a Transformer bottleneck that contains a 3 × 3 convolution, 2D positional embedding, multi-head self-attention, GELU, hybrid attention, and GCT; The inset on the right shows the shared encoder/decoder block. The GCT module is shown below it. (b) detailed structure of the hybrid attention block.

#### Convolutional block

The basic building block (**Fig 3(a)**) of HGAT-Former is a convolutional unit, consisting of a 3×3 convolution followed by group normalization (*GN*), Swish activation, and gated channel transformation (GCT). Two such units are stacked to form the convolutional block, which is shared by every encoder and decoder stage.

The Group normalization (*GN*) is used throughout the convolutional pathway to provide batch-independent feature normalization. This is particularly suitable for high-resolution microscopy segmentation, where the memory requirements of 512×512 input images and attention layers constrain the batch size. Unlike batch normalization, *GN* computes normalization statistics within channel groups for each sample independently. For a feature map *F*, the channels are divided into *G* groups, and normalization is performed independently within each group as-

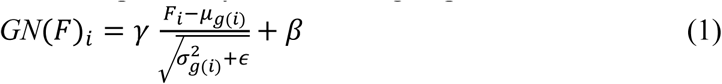

where *μ_g_*_(*i*)_ and 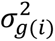 are the mean and variance of the group containing element *i*, *γ* and *β* are learnable scale and shift parameters, and *ε* is a small constant for numerical stability. The activation used throughout is Swish, *δ*(*x*) = *x σ*(*x*), where *σ*(*x*) = 1/(1 + *e^x^*) is the logistic sigmoid. Unlike the rectified linear unit (ReLU), Swish is smooth and non-monotonic and retains small negative responses rather than setting all negative inputs to zero. These properties, together with its reported performance improvements over ReLU in several deep-network benchmarks, motivated its selection in the proposed model [45].

GCT recalibrates channels with very few parameters. We used the *L*_2_ norm form of GCT. For a feature map *F* = [*f*_1_, …, *f_C_*] with *C* channels, it first computes a global embedding of each channel (*s_c_*) from the *L*_2_ norm of its spatial activations, scaled by the learnable weight *α_c_*. It then normalizes the embeddings across channels (*ŝ_c_*) to create competition between channels. Finally, a *tan*ℎ gate is applied to rescale each channel. All these can be represented as:

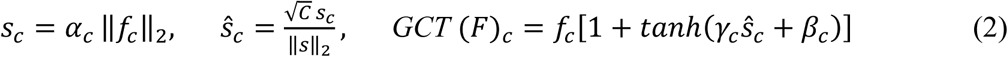

where *α_c_*, *γ_c_*, and *β_c_* are learnable per-channel embedding, gating, and bias weights. Because the gate multiplies *f_c_* by [1 + tanh(.)], the input is passed through an identity path and is only rescaled by the gate. When *γ_c_* and *β_c_* are near zero, the gate approximates an identity mapping, which stabilizes early training; as training proceeds, channels are strengthened or suppressed according to their competition with other channels. Our earlier csPWS study showed that GCT improves the segmentation of low-contrast nuclei [16]. HGAT-Former extends this idea by applying GCT attention throughout the network rather than at a single location.

#### Multi-scale dilated block

Nuclei in csPWS images vary in size, and their boundaries often blend into the surrounding cytoplasm, so their recognition requires both local texture and broader context. In the first three encoder stages, a multi-scale dilated block (*MSD*) follows the convolutional block. It applies four parallel 3×3 convolutions with dilation rates *r* ∈ {1,2,4,8} to capture spatial information at multiple receptive-field scales. These different dilation rates enable the network to extract fine-grained local features while incorporating broader contextual information without increasing the convolutional kernel size or reducing spatial resolution. This multi-scale feature extraction is particularly beneficial for representing nuclei with varying morphological characteristics and spatial distributions in csPWS microscopy images. The resulting feature maps are concatenated and projected through a 1×1 convolution to obtain an integrated multi-scale representation. It can be shown as Eq. (3).

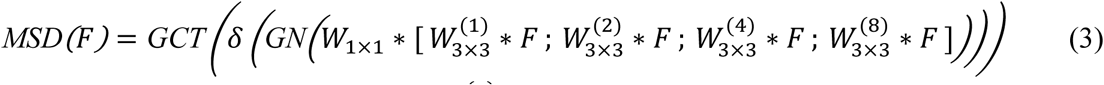

where *F* denotes the input feature map, 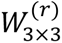 is a 3×3 convolution with dilation rate *r*, *W*_1×1_ denotes the pointwise projection kernel, ∗ denotes convolution operation, and [;] denotes channel-wise concatenation. The effective receptive field of each branch is 3 + 2(*r* − 1) pixels, so the four branches cover 3, 5, 9, and 17 pixels without any loss of resolution. Together they capture the nuclear interior, the boundary, and the surrounding cytoplasm.

#### Hybrid channel-spatial attention block

The proposed Hybrid Attention module (*HA*) combines two complementary branches, sequential channel-spatial attention with parallel channel-spatial attention. The sequential branch first applies channel attention *M_c_* to the input feature *F*, followed by spatial attention *M_s_*, allowing spatial features to be refined based on channel-weighted responses. This operation can be expressed as in Eq. (4), where ⊗ denotes element-wise multiplication, *F*′represents the channel-refined feature map, and *F_seq_* denotes the output of the sequential attention branch.

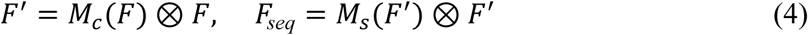

In contrast, the parallel branch independently computes channel and spatial attention from the same input feature map. Their outputs are combined through element-wise addition and subsequently refined. This design preserves complementary channel and spatial cues without making either branch dependent on the other. Such independence is particularly beneficial for csPWS images, where nuclear identification may rely on subtle textural variations, weak peripheral boundaries, and modality-specific intensity contrasts. It is expressed as:

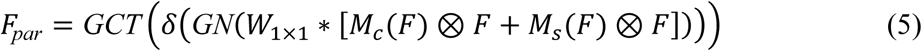

Finally, the outputs of both branches are concatenated, fused through convolution, and combined with the original input via a residual connection:

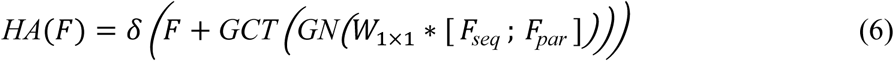

This dual-path design integrates sequential feature recalibration with complementary channel-spatial information to enhance feature representation for accurate nuclei segmentation.

#### Loss Functions

Accurate nucleus segmentation requires the model to identify foreground pixels, recover complete nuclear regions, and precisely delineate often weak or irregular boundaries. Because no single loss function optimizes all these properties equally, we evaluated pixel, region, structure, and boundary-aware loss functions to exploit their complementary strengths and achieve balanced segmentation performance. We systematically evaluate loss functions and their performance in various deep learning models.

Let *y_i_* ∈ {0,1} be the reference label (mask), *p_i_* ∈ (0,1) the predicted foreground probability at pixel *i* of an image with *N* pixels and *ε* is a small smoothing constant.

**Binary Cross-entropy (BCE) loss** measures the pixelwise discrepancy between predicted foreground probabilities and binary reference labels. It is represented by Eq. (7).

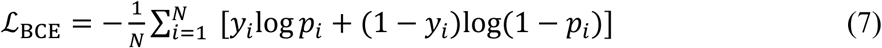

This BCE loss provides dense supervision by penalizing classification errors at every pixel. However, when background pixels substantially outnumber nuclear pixels, their aggregate contribution can dominate the loss. Dice and IoU losses address this limitation by optimizing set-level overlap rather than treating each pixel independently.

**Dice loss** normalizes the foreground intersection by the combined predicted and reference areas, whereas **IoU loss** normalizes it by their union; therefore, both emphasize recovery of the complete nuclear region and are less sensitive to foreground-background imbalance than ordinary BCE. They are represented by Eq. (8), and (9).

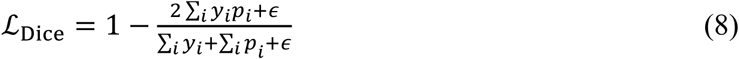

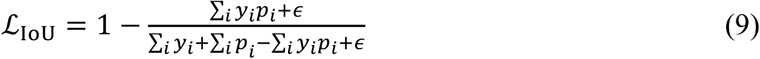

**Focal loss** in Eq. (10) further down-weights well-classified pixels through its focusing factor (1 − *p_i_*)*^γ^*, emphasizing uncertain or misclassified samples, including weakly contrasted nuclear pixels and background structures resembling nuclei.

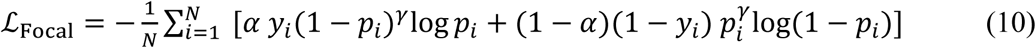

where *α* = 0.25 controls class weighting and *γ* = 2 controls the degree of hard-example focusing in our implementation.

In addition to these individual loss functions, we also formulated equally weighted complementary pairs: BCE-Dice, Focal-Dice, BCE-IoU, and Focal-IoU, and a four-term combination assigning 25% weight to each loss to examine the trade-off between local pixel classification and global foreground overlap.

To introduce explicit nuclear-structure supervision, we formulated the **Nuclear Contour-Core Consistency (NC3) loss** using three auxiliary targets automatically derived from each binary annotation: an eroded core *c*_i_, a morphological contour *e_i_*, and a dilated contour band *b_i_*. The core term shown in Eq. (11) encourages high foreground confidence within reliable nuclear interiors:

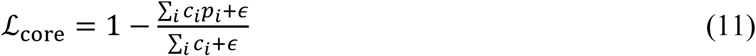

A differentiable predicted contour is approximated from local probability variations and aligned with the annotation-derived contour through a soft Dice loss shown in Eq. (12-13).

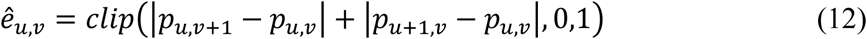

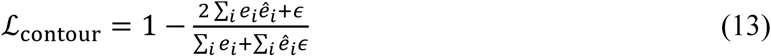

Finally, BCE is restricted to the contour-centered band so that pixels near uncertain nuclear transitions receive focused supervision, as shown in Eq. (14)

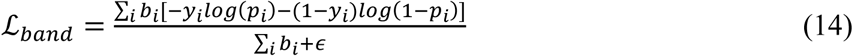

We then developed the compound weighted loss function: Focal-Dice-NC3 (*FDN*) loss, where each of these losses is combined as shown in Eq. (15-16)

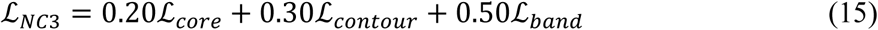

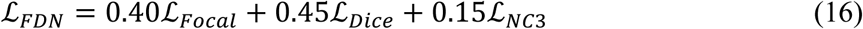

In FDN loss, focal and Dice terms provide global hard-pixel and region-overlap supervision, while NC3 promotes reliable nuclear interiors, contour consistency, and accurate classification near boundary transitions. The core, contour, and band maps were generated from the original binary mask using a 5×5 erosion kernel, a 3×3 morphological-gradient kernel, and a four-pixel contour-band radius, respectively (**Fig. 2**). The band term receives the highest weight to emphasize foreground-background discrimination near ambiguous nuclear boundaries, while the contour and core terms provide complementary supervision of contour alignment and nuclear-interior confidence. Together, these configurations enable a controlled comparison of pixel classification, region overlap, and nuclear structural supervision.

#### Training Procedure

All models were trained from scratch using identical 90:10 train-validation data splits, augmentation procedures, network architecture, and training settings to ensure that performance differences were attributable only to the loss function. Training was performed using the Adam optimizer [46] with an initial learning rate 1 × 10^−4^, a batch size of 4, and 200 epochs. Experiments were implemented in the Keras backend and performed on a workstation equipped with an Intel Xeon CPU at 4.10GHz, 128GB RAM, and an NVIDIA RTX A4500 GPU. The same patch-based inference and threshold selection were applied to every loss configuration.

#### Evaluation Metrics

Segmentation performance was evaluated per test image using complementary metrics of region overlap (IoU and DSC), pixelwise classification (sensitivity, specificity, and pixel accuracy), and boundary agreement (HD). Let *P* and *G* denote the predicted and ground-truth regions, respectively, with true positives (TP) being correctly predicted nuclear pixels, false positives (FP) being background pixels incorrectly classified as nuclear pixels, true negatives (TN) being correctly predicted background pixels, and false negatives (FN) being nuclear pixels incorrectly classified as background. IoU, a region-overlap metric, measures the intersection between predicted and ground-truth foreground regions relative to their union, whereas the Dice score/Dice similarity coefficient (DSC) measures twice their intersection relative to the sum of their areas. For both, higher values indicate better foreground overlap. They are represented by Eqs. (15) and (16) as:

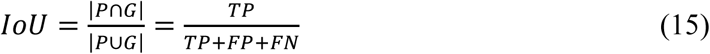

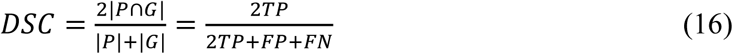

Pixelwise classification metrics, sensitivity, also known as true positive rate (TPR), measures nuclear-pixel recovery, i.e., the proportion of ground-truth nuclear pixels correctly identified, while specificity, also known as true negative rate (TNR), measures background classification, i.e., the proportion of ground-truth background pixels correctly identified. The higher sensitivity and specificity indicate better classification performance. They are represented by Eqs. (17-18).

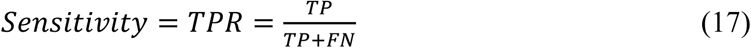

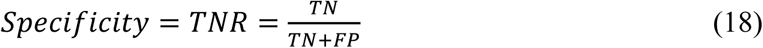

Similarly, pixel accuracy measures overall classification correctness but can be dominated by background pixels in imbalanced segmentation tasks, whereas balanced accuracy weights foreground and background equally. They are defined as in Eqs. (19-20)

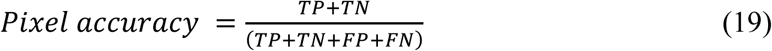

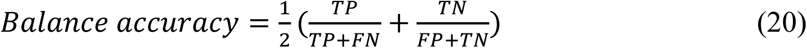

Finally, the boundary agreement was assessed using Hausdorff distance (HD), which measures the largest discrepancy between the predicted and reference nuclear contours with lower values indicating better agreement. For a predicted boundary *∂P* and ground-truth boundary *∂G*, HD is defined as-

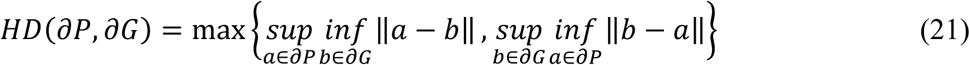

where *a* and *b* are boundary points of the predicted and reference contours, respectively, and ‖.‖ is the Euclidean distance. The inner infimum gives the distance from a point on one contour to the nearest point on the other, and the outer supremum takes the largest of these nearest-point distances. The first term therefore measures how far the predicted contour deviates from the reference, and the second measures how far the reference deviates from the prediction. Taking the maximum of the two makes *HD* symmetric and equal to the worst-case boundary error. *HD* is reported in µm.

## Results

### Effect of loss functions

To evaluate the contribution of various loss functions during training, we trained the proposed HGAT-Former model using all eleven loss functions separately under an identical protocol. These loss function configurations were grouped into five categories: distribution-based losses (BCE and Focal), region-based losses (Dice and IoU), pairwise distribution-region combinations (BCE + Dice, BCE + IoU, Focal + Dice, and Focal + IoU), a four-term combined loss (BCE + Focal + Dice + IoU), and contour-core based losses (NC3 and Focal + Dice + NC3). The trained model was then evaluated using complementary metrics, including IoU, DSC, sensitivity, specificity, HD, pixel accuracy, and balanced accuracy.

Table 2 summarizes the median performance of each configuration over the 42 test images for our proposed model. The single losses exhibited a clear trade-off between foreground recovery and contour accuracy. Focal loss yielded the highest median IoU (0.825) and Dice (0.908) and the lowest HD (5.115 µm) among the single losses, whereas Dice loss achieved the highest sensitivity (0.928) at the cost of the largest HD (6.096 µm). This behavior is consistent with the nature of the two loss functions: region-based losses favor capturing nuclear area, whereas distribution-based losses penalize individual misclassified pixels and thereby impose stronger constraints on the boundary. Pairing a distribution with a region-based loss increased overlap relative to the single losses. Focal-Dice reached a median IoU of 0.841 and DSC of 0.916, whereas BCE-Dice yielded a lower HD (4.46 versus 5.40 μm), indicating that better overlap did not necessarily translate into more accurate boundary delineation. Adding NC3 to Focal+Dice yielded the best results across all reported metrics in Table 2, with median IoU/DSC of 0.849/0.927, sensitivity/specificity of 0.942/0.989, and pixel/balanced accuracy of 0.989/0.965. Furthermore, this configuration yielded the lowest HD of 3.139 µm, suggesting more accurate spatial alignment between predicted and reference boundaries. NC3 alone produced an HD of 11.95 μm. NC3 supervises the nuclear core, contour, and transition band without directly optimizing global overlap, so it is effective as a complementary structural term rather than as an independent loss.

**Table 2.** Loss-function comparison on the proposed HGAT-Former model for test samples. The best value in each column is shown in bold. Abbreviations: Acc. means Accuracy.

| **Loss** | **IoU** | **DSC** | **Sensitivity** | **Specificity** | **HD (µm)** | **Pixel Acc.** | **Balance Acc.** |
|---|---|---|---|---|---|---|---|
| BCE | 0.816 | 0.893 | 0.921 | 0.982 | 5.231 | 0.983 | 0.953 |
| Focal | 0.825 | 0.908 | 0.918 | 0.982 | 5.115 | 0.983 | 0.952 |
| Dice | 0.821 | 0.904 | 0.928 | 0.984 | 6.096 | 0.981 | 0.950 |
| IoU | 0.815 | 0.906 | 0.925 | 0.982 | 5.323 | 0.982 | 0.949 |
| BCE+Dice | 0.833 | 0.904 | 0.920 | 0.985 | 4.460 | 0.982 | 0.953 |
| BCE+IoU | 0.832 | 0.912 | 0.916 | 0.987 | 4.575 | 0.983 | 0.950 |
| Focal + Dice | 0.841 | 0.916 | 0.917 | 0.986 | 5.400 | 0.983 | 0.952 |
| Focal+IoU | 0.834 | 0.912 | 0.911 | 0.982 | 4.718 | 0.984 | 0.950 |
| BCE+Focal+Dice+IoU | 0.840 | 0.913 | 0.913 | 0.981 | 4.585 | 0.985 | 0.964 |
| NC3 | 0.823 | 0.903 | 0.911 | 0.983 | 11.95 | 0.979 | 0.953 |
| Focal+Dice+NC3 | **0.849** | **0.927** | **0.942** | **0.989** | **3.139** | **0.989** | **0.965** |

To provide a complementary visual comparison of the overlap-based metrics, Fig. 4 presents a radar plot of the median IoU and DSC values for all eleven configurations. This representation facilitates the simultaneous assessment of the two principal region-overlap measures and highlights differences among individual and combined loss functions. Median Dice was consistently higher than median IoU, as expected from the mathematical relationship between the two metrics, and the gap between them was similar across all losses. On the full (0-100%) scale, the configurations form a nearly regular polygon, indicating that every loss achieved high overall overlap and that the absolute differences between them are modest (median IoU 81.5-84.9%; median Dice 89.3-92.7%). Focal+Dice+NC3 exhibits the largest overall coverage across both metrics, with median IoU and DSC values of 84.9% and 92.7%, respectively. Although several combinations, particularly Focal+Dice and the combined conventional loss configurations, also demonstrate competitive performance, the inclusion of NC3 further improves both overlap measures. These results indicate that incorporating contour-core structural supervision provides complementary benefits beyond conventional pixelwise and region-based optimization.

**Fig. 4.**
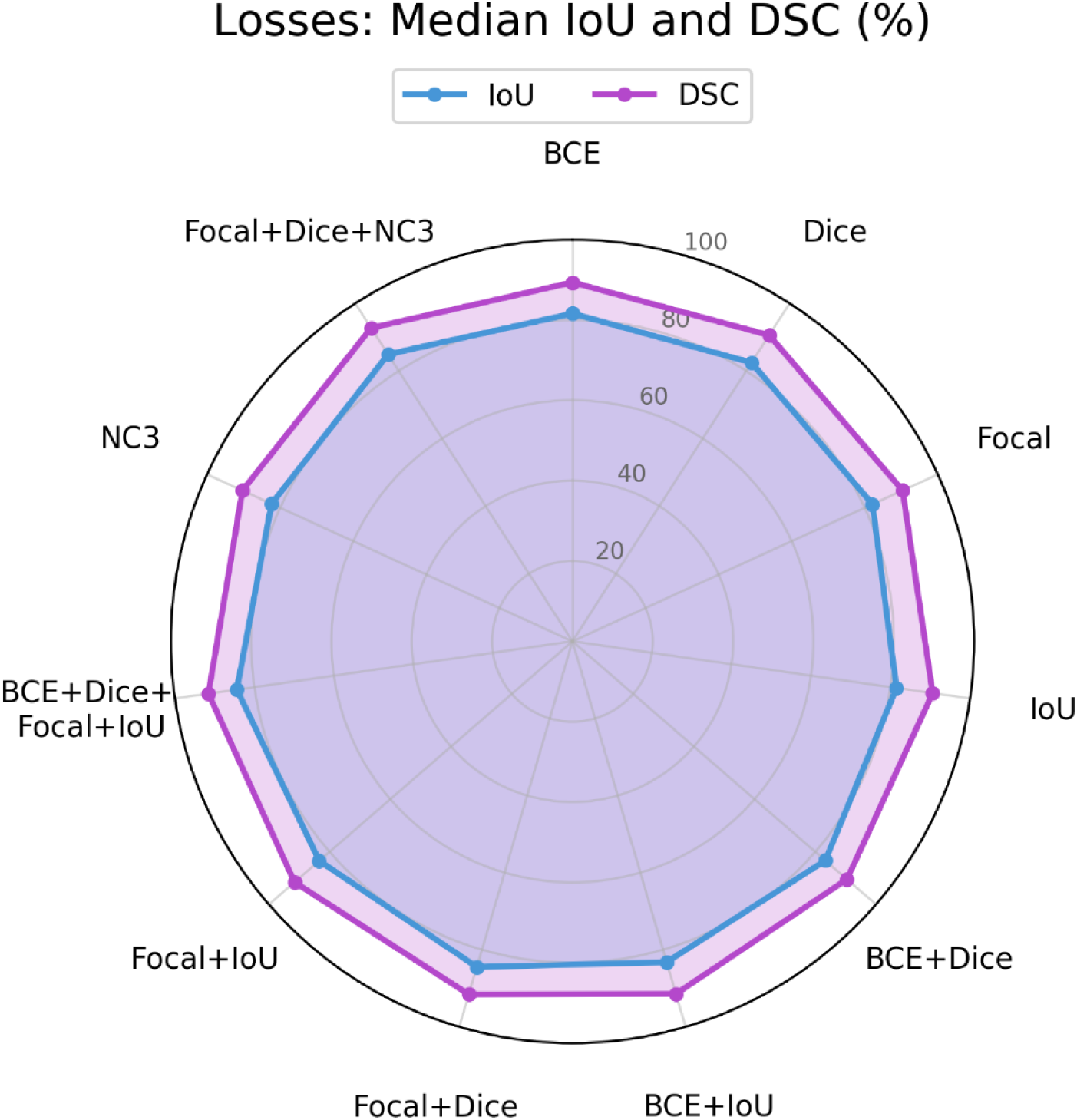
Radar plot comparing median IoU and DSC of the proposed HGAT-Former model across the eleven loss configurations to demonstrate overall overlap performance on a radial scale of 0-100%.

To further examine the consistency of these improvements across individual test images, Fig. 5 presents box plots showing the distributions of IoU, DSC, and HD for all evaluated loss configurations, with each point representing one image. Unlike the median values reported in Table 2, these distributions provide insight into the variability of segmentation performance and the occurrence of extreme predictions across the test dataset. For IoU (Fig. 5a) and Dice (Fig. 5b), the interquartile range of Focal + Dice + NC3 is shifted upward with a favorable central tendency relative to the other configurations, and its lower whisker is the highest among all losses, indicating fewer poorly segmented images. NC3 alone exhibits the widest lower tail, with several results falling below an IoU of 0.75. For HD (Fig. 5c), Focal + Dice + NC3 attains the lowest median and one of the narrowest interquartile ranges, comparable to those of the BCE and IoU losses. In addition, most other configurations and NC3 alone, in particular, contain individual results with HD values exceeding 25 µm, which correspond to spurious fragments or locally misplaced contours, suggesting that structural supervision alone is insufficient to achieve consistently accurate nuclei segmentation. The improved distribution observed when NC3 is combined with Focal and Dice losses further supports the complementary contributions of pixel-level classification, region-overlap optimization, and contour-core structural supervision.

**Fig. 5.**
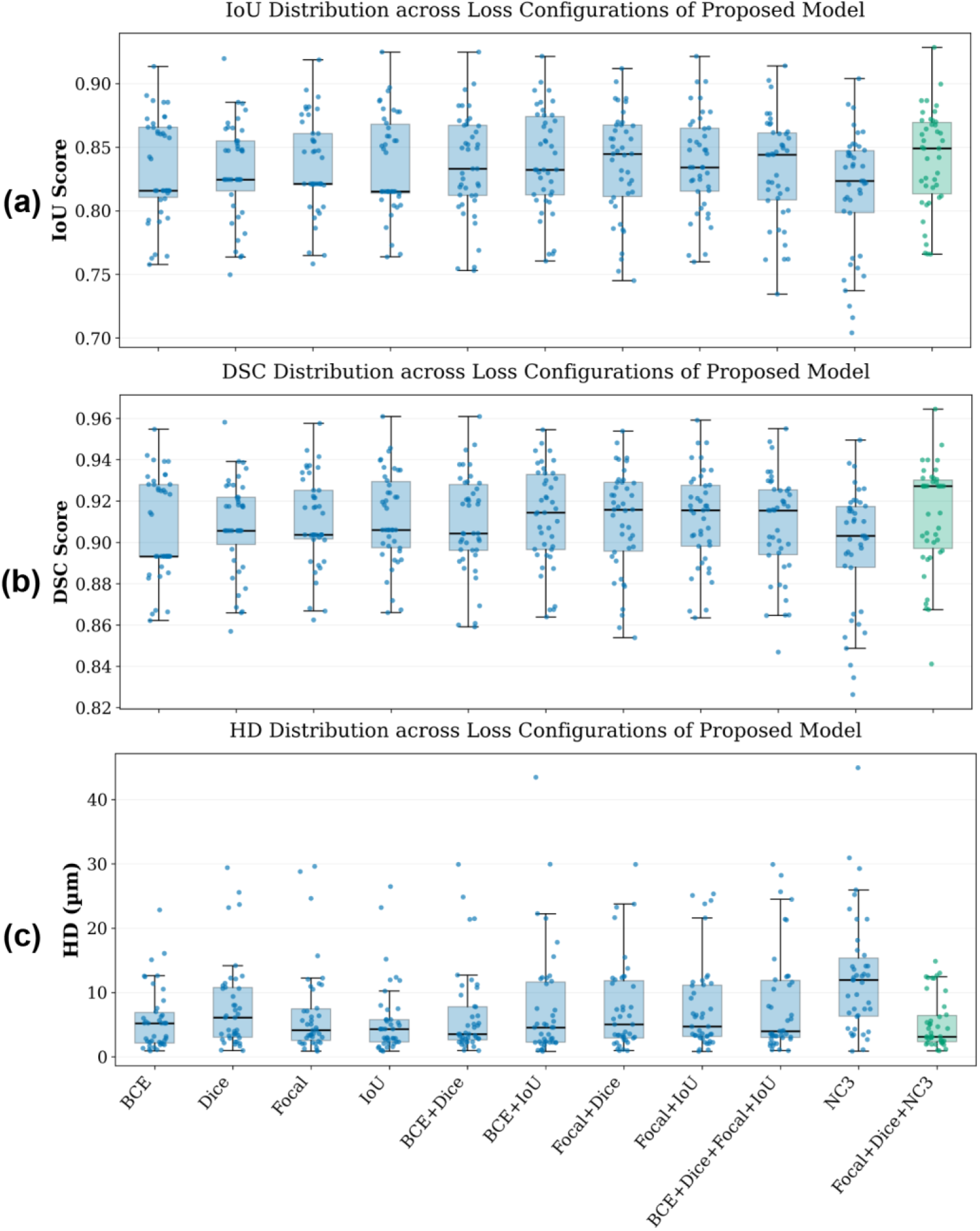
Per-image distributions of (a) IoU, (b) DSC, and (c) Hausdorff distance (HD, µm) across the eleven loss configurations of the proposed HGAT-Former model. All panels share a common x-axis, with the loss configurations labeled at the bottom. Box plots illustrate the median, interquartile range, and variability of each metric. Higher IoU and DSC and lower HD indicate better segmentation performance. Focal + Dice + NC3 loss results are highlighted in green.

### Performance across cell lines and image types

To assess whether these trends generalize across imaging conditions, median Dice and HD were computed separately for each combination of cell line (A549, U2OS, and HCT116) and image type (BF, Σ, and SW). Fig. 6 presents heatmaps of these measurements across all eleven evaluated loss configurations and nine cell-line image-type combinations.

**Fig. 6.**
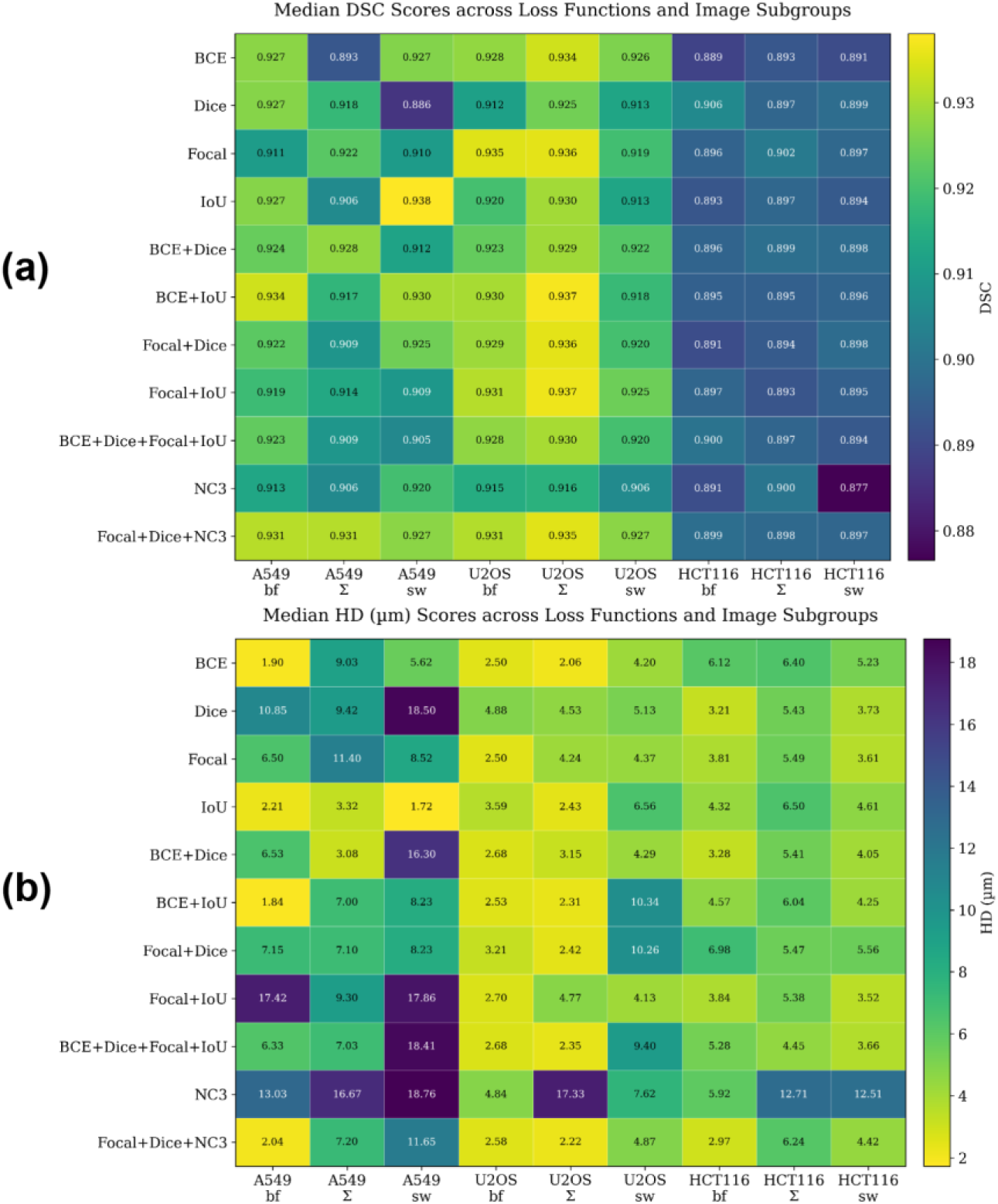
Median (a) DSC and (b) HD (µm) of the proposed HGAT-Former model for each loss configuration, evaluated on A549, U2OS, and HCT116 cell lines, each comprising BF, Σ, and SW image types. Cell annotations indicate the median value for each loss-subgroup combination. Higher Dice scores and lower HD values indicate better segmentation performance.

Fig. 6(a) illustrates the distribution of median DSC values across the evaluated subgroups. Focal+Dice+NC3 maintained consistently high overlap performance, with DSC values ranging from 0.897 to 0.935 across all nine combinations. It achieved DSC values of 0.931, 0.931, and 0.927 for A549 cell BF, Σ, and SW images, respectively, and 0.931, 0.935, and 0.927 for the corresponding U2OS images. For HCT116, the DSC values were 0.899, 0.898, and 0.897, respectively. These values for HCT116 cell line are lower than those for other cell lines because of their smaller and more densely packed nuclei, which are more challenging to segment. These results demonstrate that the combined loss formulation maintains relatively consistent foreground segmentation performance across different cell lines and imaging conditions. Although some individual configurations achieved higher DSC values in specific subgroups, Focal+Dice+NC3 demonstrated consistently competitive performance across the evaluated combinations.

Fig. 6(b) further examines boundary-distance performance using median HD values, where lower values indicate closer agreement between predicted and reference nuclear boundaries. It can be seen that the boundary accuracy was more sensitive to the imaging condition than overlap. A549 cell SW images constituted the most challenging subgroup, with median HD exceeding 8 µm for most losses, whereas U2OS BF and Σ images yielded HD values below 5 µm for nearly all configurations. Although Focal + Dice + NC3 achieved the lowest overall median HD (3.139 µm), it was not the best-performing loss in every subgroup. For example, BCE yielded the lowest HD on U2OS Σ images (2.06 µm, versus 2.22 µm for Focal + Dice + NC3), and the IoU loss yielded the lowest HD on A549 SW images (1.72 µm, versus 11.65 µm for Focal + Dice + NC3). Thus, no individual loss consistently achieved a lowest HD across all evaluated cell-line and image-type subgroups. Focal+Dice+NC3 nevertheless performed well with comparatively low HD values for A549 cell BF (2.04 µm), and HCT116 cell BF (2.97 µm). However, its performance varied across other subgroups, particularly A549 SW (11.65 µm) and HCT116 Σ (6.24 µm), indicating that boundary localization remains dependent on the imaging condition. In comparison, NC3 alone exhibited relatively large HD values across several subgroups, reaching 18.76 µm for A549 SW and 17.33 µm for U2OS Σ. This observation further suggests that incorporating structural supervision alongside pixelwise and region-based loss functions is more effective than relying on NC3 alone.

### Qualitative results

Visual comparisons of representative segmentation outputs provide additional insight into the differences among loss configurations, particularly in terms of nuclear identification, region preservation, and boundary accuracy. Fig. 7 presents a comprehensive comparison of all eleven loss-function configurations evaluated using the proposed HGAT-Former model.

**Fig. 7.**
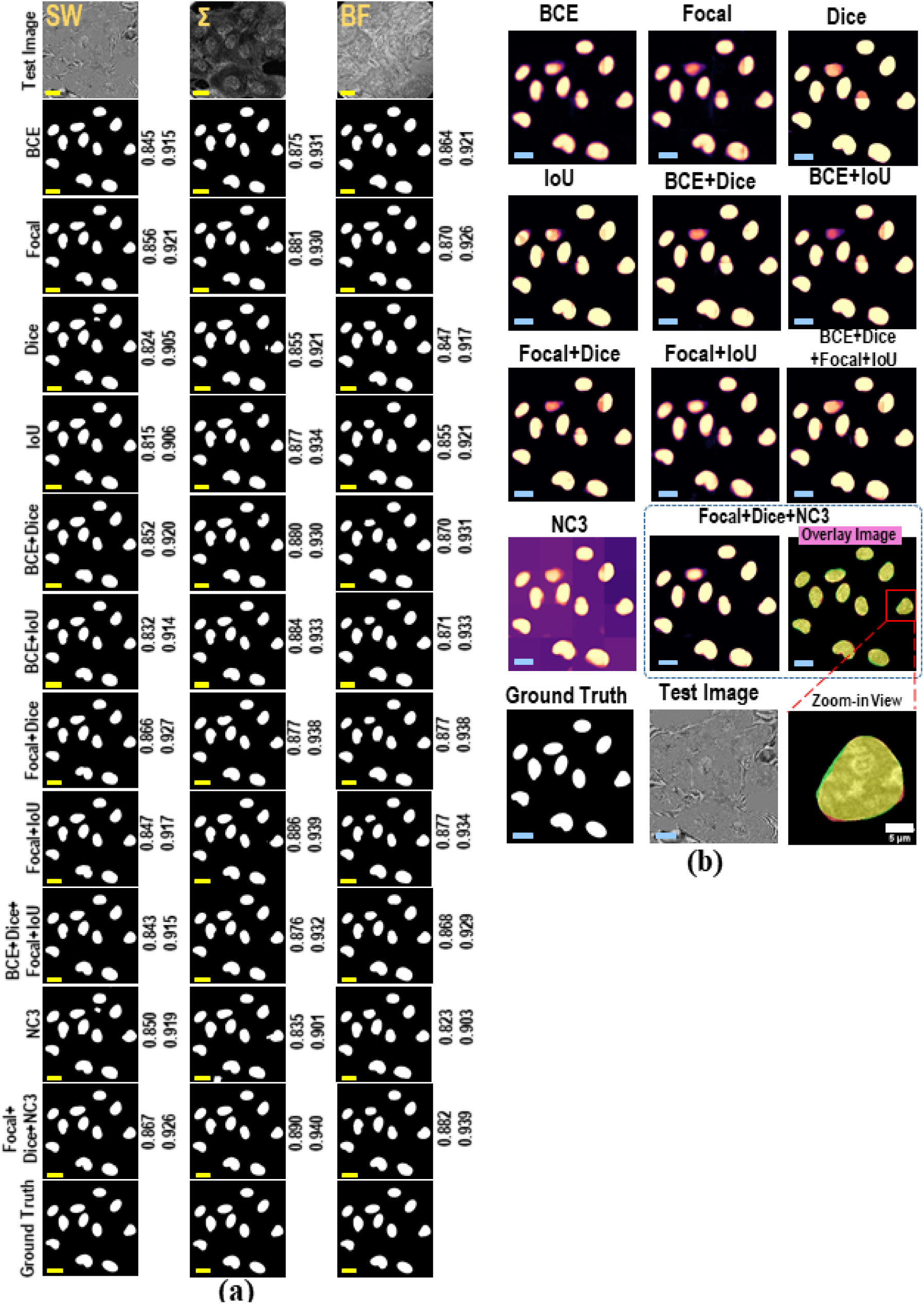
Qualitative comparison of eleven loss-function configurations for the proposed HGAT-Former model. (a) Predicted nuclear masks for SW, Σ, and BF images, with corresponding IoU (first value) and DSC (second value) values of A549 cell line. The ground-truth masks are presented in the bottom row. (b) Representative probability maps and segmentation visualizations illustrating nuclear localization and boundary delineation. The ground-truth mask and test image are provided in the last row for reference. The overlay of the Focal + Dice + NC3 prediction on the ground truth (last image of 4^th^ row), with a zoomed view of the boxed nucleus, shows the agreement between predicted and reference nuclear regions. Scale bar: 20 µm (5 µm in the zoomed view).

Fig. 7 (a) shows the predicted binary nuclear masks for the same field of view across SW, Σ, and BF images of A549, together with the corresponding per-image IoU and DSC values. Although all configurations successfully recovered the principal nuclear structures, noticeable differences were observed in the completeness of nuclear regions, boundary delineation, and suppression of spurious predictions. In particular, the individual Dice and IoU losses, as well as NC3 alone, exhibited small false-positive fragments and irregular boundary projection, most prominently in the Σ image. In contrast, the combined Focal+Dice+NC3 loss produced comparatively well-defined and spatially coherent nuclear masks, preserving individual nuclear structures while minimizing unwanted foreground regions. This configuration achieved the highest IoU across all three image types (0.867, 0.890, and 0.882 for SW, Σ, and BF, respectively) and the highest or near-highest DSC values (0.926, 0.940, and 0.939, respectively).

Fig. 7 (b) further supports these observations through representative probability maps and corresponding visual overlays for the evaluated loss configurations. In these maps, brighter regions indicate higher predicted confidence in nuclear localization, whereas darker regions represent lower confidence. The Focal+Dice+NC3 combination exhibits spatially coherent nuclear responses, relatively consistent nuclear interiors, a strong positive boundary region, and clear separation between neighboring nuclei, indicating improved localization and delineation of individual nuclear structures. The agreement between the quantitative metrics in Fig. 7 (a) and the qualitative probability-map and overlay visualizations in Fig. 7 (b) highlights the effectiveness of integrating pixel-level classification, region-based overlap, and contour-core structural supervision for accurate nuclear segmentation in csPWS microscopy images. The overlay visualization in Fig. 7 (b) (last image of the fourth row) further illustrates the agreement between predicted and ground-truth nuclear regions. The yellow boundary represents correctly segmented regions, green highlights undersegmented areas (missed ground-truth pixels), and red indicates oversegmented regions (false-positive predictions extending beyond the reference boundaries). The zoomed view shows this peripheral band in detail, with a thin green edge on one side and a thin red edge on the other. This pattern indicates a small local contour offset, not a missed or spurious nucleus, and is consistent with the low HD for this configuration. The predominance of yellow regions and limited green and red discrepancies demonstrate the accuracy of nuclear localization and delineation.

Fig. 8 provides a closer, contour-level comparison of Focal, Focal + Dice, and Focal + Dice + NC3 on representative U2OS, HCT116, and A549 cell test images. Green predicted contours and red ground-truth contours show broadly similar nuclear delineation, with localized improvements highlighted by yellow arrows, including small spurious contours that appear with Focal loss and not with the Focal + Dice + NC3 losses. In these regions, Focal + Dice + NC3 achieved closer contour agreement with ground truth and the lowest HD in all three examples. Although the visual differences are subtle at the displayed scale, HD decreased relative to Focal loss from 3.20 to 2.85 µm for U2OS, from 3.57 to 2.75 µm for HCT116, and from 2.20 to 1.90 µm for A549, confirming the improved boundary agreement observed quantitatively. IoU and DSC changed together with HD: IoU rose from 0.85 to 0.88 for U2OS, from 0.83 to 0.88 for HCT116, and from 0.88 to 0.89 for A549. These improvements provide additional evidence that combining pixel-level classification and region-overlap optimization with contour-core structural supervision improves boundary delineation. Further, the zoomed views show that the predicted (green) and ground-truth (red) contours nearly coincide, with only a narrow, localized band of separation along the nuclear boundary. This indicates a small local contour offset and not a missed or spurious nucleus. Collectively, the probability maps, segmentation overlays, and contour-level comparisons demonstrate the complementary benefits of the proposed loss combination in achieving confident nuclear localization and more accurate boundary delineation.

**Fig. 8.**
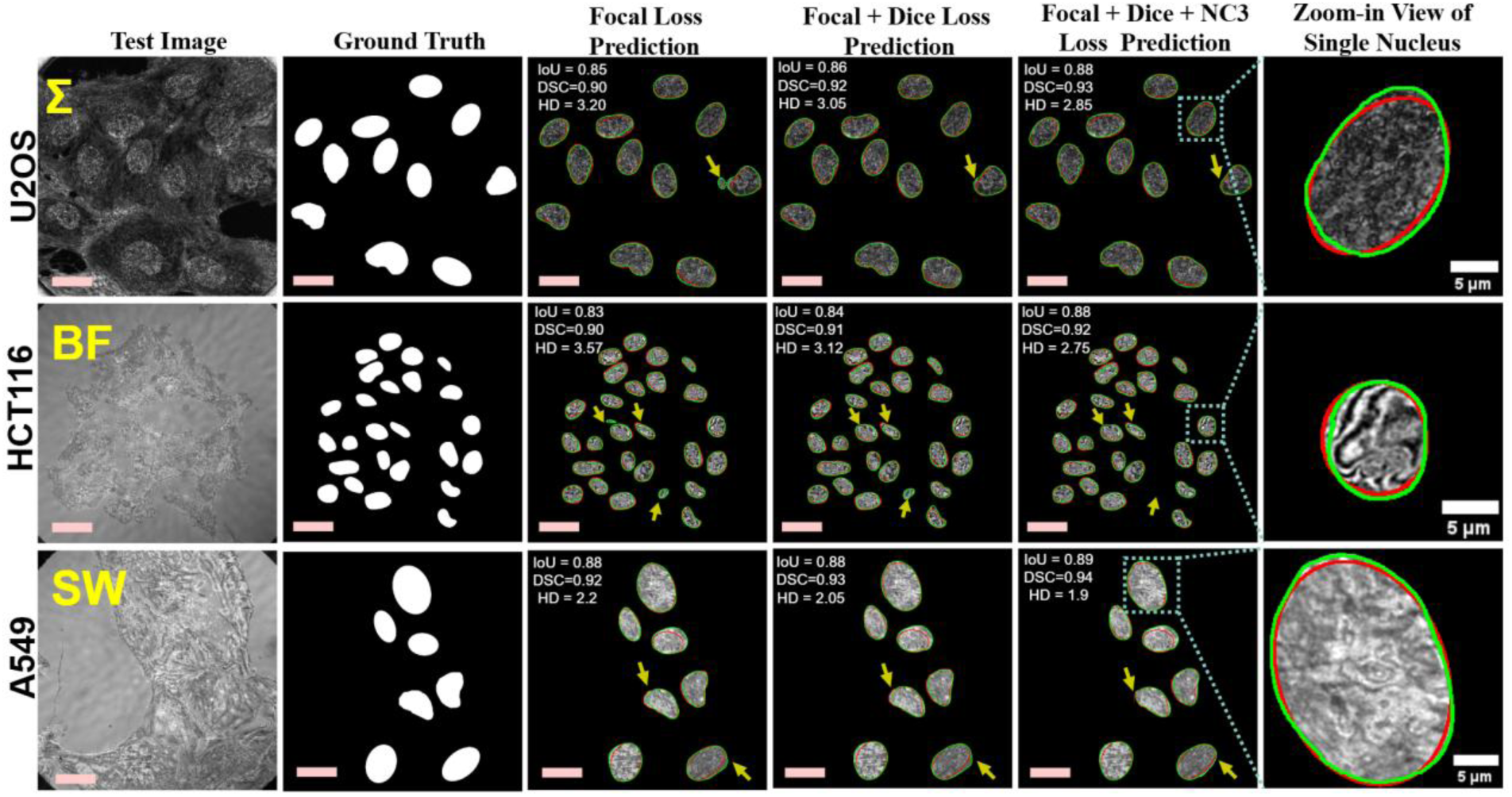
Contour-level comparison of Focal, Focal + Dice, and Focal + Dice + NC3 on representative U2OS (Σ), HCT116 (SW), and A549 (BF) test images. Green and red contours indicate predictions and ground truth nuclear boundaries, respectively. Yellow arrows highlight localized improvements, and the last column shows a zoomed view of one nucleus from the Focal + Dice + NC3 prediction. Scale bar: 20 µm (5 µm in the zoomed view).

### Comparison across architectures

Having identified Focal + Dice + NC3 as the most effective loss formulation, its performance was further evaluated across seven baseline segmentation architectures using the same training and evaluation protocol as the proposed HGAT-Former model. Table 3 summarizes the median segmentation performance of the proposed HGAT-Former and the baseline architectures across our 42 test images.

**Table 3.** Performance comparison of the proposed HGAT-Former and seven baseline segmentation architectures using Focal+Dice+NC3 loss using median values. The best value in each column is shown in bold.

| **Model** | **IoU** | **Dice** | **Sensitivity** | **Specificity** | **HD (µm)** | **Pixel Acc.** | **Balance Acc.** |
|---|---|---|---|---|---|---|---|
| UNet | 0.821 | 0.902 | 0.915 | 0.986 | 10.85 | 0.979 | 0.950 |
| UNet++ | 0.807 | 0.890 | 0.891 | 0.986 | 12.20 | 0.968 | 0.949 |
| Res-UNet | 0.828 | 0.908 | 0.918 | 0.987 | 8.75 | 0.971 | 0.953 |
| DeepLabV3+ | 0.781 | 0.875 | 0.881 | 0.981 | 16.50 | 0.965 | 0.931 |
| SE-UNet | 0.830 | 0.910 | 0.920 | 0.987 | 6.48 | 0.972 | 0.954 |
| GCT-UNet | 0.825 | 0.903 | 0.910 | 0.981 | 5.446 | 0.982 | 0.951 |
| TransUNet | 0.824 | 0.901 | 0.910 | 0.981 | 5.456 | 0.981 | 0.952 |
| HGAT-Former (proposed) | **0.849** | **0.927** | **0.940** | **0.989** | **3.139** | **0.989** | **0.965** |

The proposed HGAT-Former achieved the best performance across all seven-evaluation metrics compared to all baseline models, obtaining a median IoU of 0.849 and a DSC of 0.927. It also achieved the highest sensitivity (0.940) and specificity (0.989), indicating effective nuclear detection and background suppression. Furthermore, HGAT-Former yielded the lowest HD (3.139 µm), demonstrating improved boundary localization compared with the baseline architectures. Its pixel accuracy (0.989) and balanced accuracy (0.965) were also the highest among the evaluated models. Among the baseline architectures, SE-UNet achieved the highest IoU (0.830) and DSC (0.910), followed closely by Res-UNet, with corresponding values of 0.828 and 0.908. However, their boundary-distance performance remained inferior to that of HGAT-Former, with HD values of 6.48 and 8.75 µm, respectively. GCT-UNet and TransUNet exhibited the lowest HD among the remaining baselines, at 5.446 and 5.456 µm, respectively, despite achieving comparatively lower overlap scores. In contrast, UNet++ and DeepLabV3+ demonstrated weaker segmentation performance, with DeepLabV3+ obtaining the lowest IoU (0.781) and DSC (0.875), together with the highest HD (16.50 µm). This suggests that the coarse output stride and large upsampling factors of DeepLabV3+ may be poorly suited to recovering the fine nuclear boundaries present in csPWS images. Overall, these results demonstrate that the proposed HGAT-Former provides improved nuclear-region recovery and boundary localization compared with the evaluated baseline architectures when trained using Focal+Dice+NC3. The simultaneous improvement in overlap-based, pixel-classification, and boundary-distance metrics highlights the effectiveness of the proposed architecture in capturing nuclear structures and delineating their boundaries in csPWS microscopy images.

Fig. 9 presents a radar plot of the median IoU and DSC values across all eight architectures. HGAT-Former occupies the outermost position for both metrics, reflecting its superior overlap performance relative to the baseline models. The remaining architectures exhibit relatively similar performance, with more noticeable reductions for UNet++ and DeepLabV3+. In particular, DeepLabV3+ shows the most pronounced inward deviation in both metrics, consistent with its lower median scores in Table 3. The radar plot therefore provides a complementary visualization of the numerical differences and highlights the advantage of HGAT-Former in recovering nuclear regions.

**Fig. 9.**
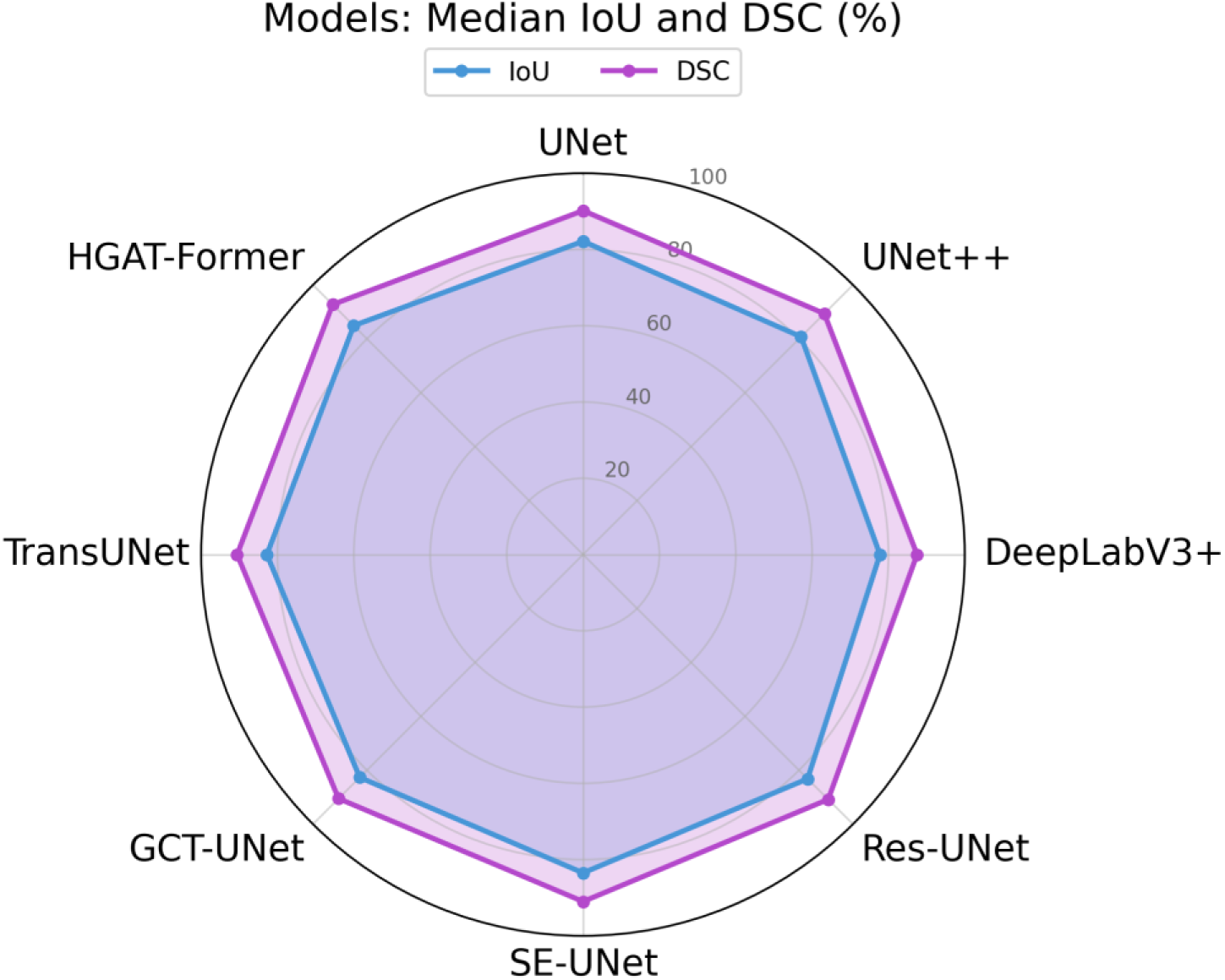
Radar plot comparing median IoU and DSC to demonstrate overall overlap performance on a radial scale 0-100%.

Fig. 10 further examines the distribution of segmentation performance across all 42 test images using box plots of IoU (Fig. 10a) and DSC (Fig. 10b) for all baseline models and the proposed HGAT-Former model, with overlaid points indicating individual test images. These distributions provide additional insight into the variability and consistency of each architecture beyond the median values reported in Table 3. HGAT-Former exhibits the highest median IoU and DSC, together with comparatively favorable lower whisker positions, indicating stronger performance on challenging test images. Its IoU lower whisker reaches approximately 0.766, compared with approximately 0.665-0.752 among the baseline architectures. Similarly, the DSC interquartile range for HGAT-Former (approximately 0.897-0.930) is shifted toward higher values relative to the other models. In contrast, DeepLabV3+ exhibits a broader distribution toward lower scores, including several low-performing observations, indicating greater difficulty in consistently recovering nuclear regions across the test images. The relatively favorable distributions of HGAT-Former across both metrics suggest that its performance advantage is not limited to a higher median but is also reflected in its behavior across individual test images.

**Fig. 10.**
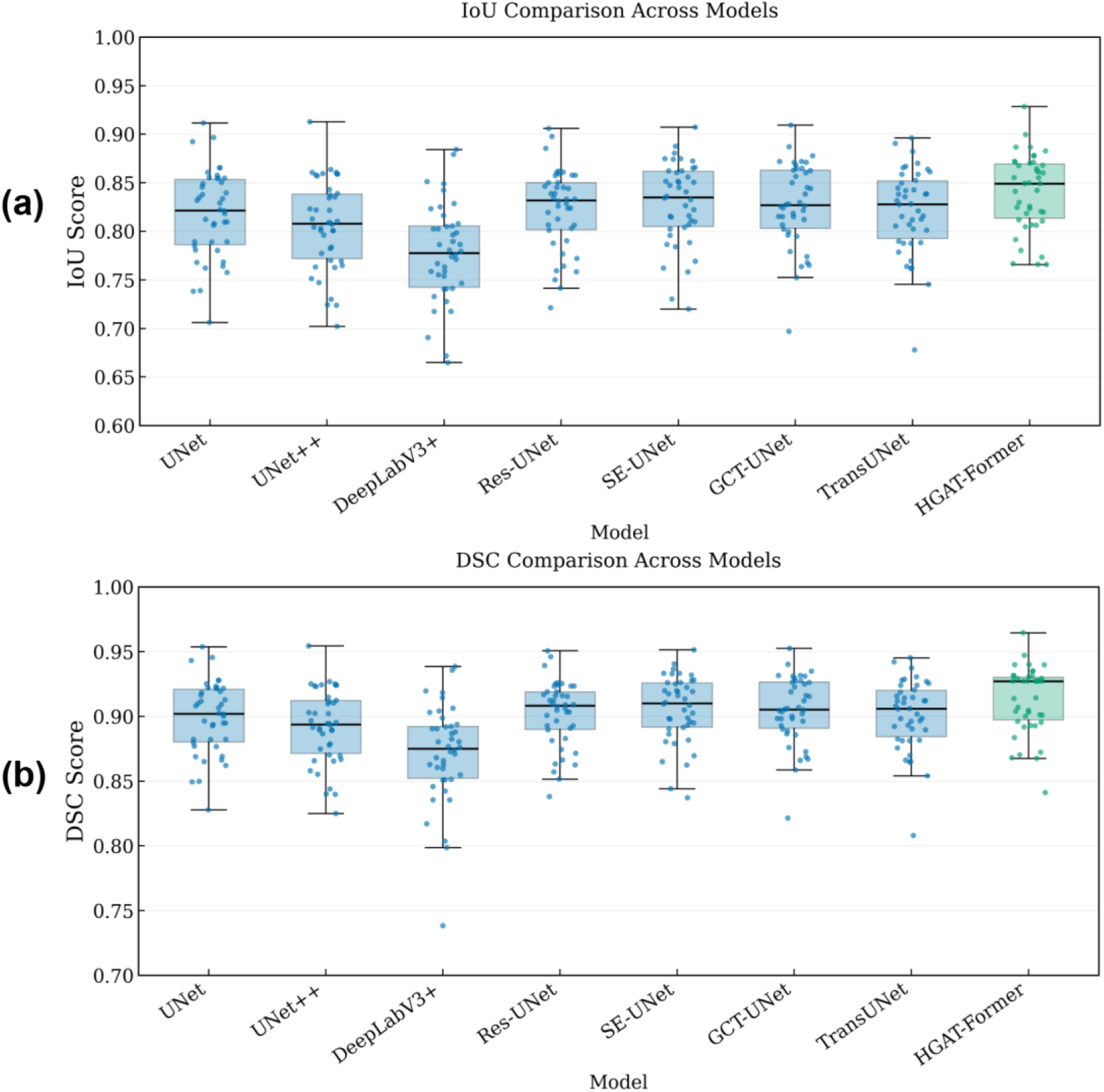
Distribution of segmentation performance across all test images for the proposed HGAT-Former and seven baseline architectures: (a) IoU and (b) DSC. Box plots represent the median, interquartile range, and whiskers, with individual image-level scores overlaid. HGAT-Former is highlighted in green.

GCT-UNet and TransUNet, which were developed in our earlier csPWS studies [16], [22], also demonstrated competitive performance when trained using Focal+Dice+NC3. For example, GCT-UNet achieved median IoU and DSC values of 0.825 and 0.903, respectively, compared with previously reported values of 0.80 and 0.88 on HCT116 cells [16]. Although differences in datasets and evaluation protocols prevent a direct comparison, these improved evaluation scores suggest that the combined loss function also provides benefits on our previous models.

Overall, the quantitative results in Table 3, the overlap comparison in Fig. 9, and the distributional analysis in Fig. 10 consistently demonstrate the superior performance of HGAT-Former among the evaluated architectures. Its improved region overlaps, pixel-level classification, and boundary localization, together with favorable performance distributions across the test images, support its suitability for nuclear segmentation in csPWS microscopy images.

### Pixel-level and boundary analysis

Across the evaluated loss configurations, specificity ranged from 0.981 to 0.989, while pixel accuracy ranged from 0.979 to 0.989 (Table 2). These high specificity values indicate that most background pixels were correctly classified, but do not describe the recovery of nuclear pixels or the spatial agreement of nuclear contours. Pixel accuracy summarizes overall classification performance but can be dominated by correct background predictions when background pixels predominate. Sensitivity (0.911–0.942) complements specificity by measuring nuclear-pixel recovery, whereas balanced accuracy (0.949–0.965) gives equal weight to foreground and background classification. Nevertheless, these pixel-level metrics do not explicitly characterize the spatial distribution of segmentation errors. Notably, HD exhibited greater variation across loss configurations, ranging from 3.139 to 11.95 µm, compared with the relatively narrow IoU range of 0.815-0.849. For example, standalone NC3 and BCE both achieved a specificity of approximately 0.98 and similar median IoU values of 0.823 and 0.816, respectively, yet their median HD values differed considerably, at 11.95 and 5.231 µm. Focal + Dice + NC3 achieved the highest median IoU (0.849) and the lowest median HD (3.139 µm). This difference suggests that the evaluated loss functions influence boundary localization and spatial discrepancies more substantially than overall foreground overlap. In particular, similar overlap scores may conceal differences in localized contour deviations and false-positive regions. These findings highlight the importance of incorporating boundary-sensitive metrics, such as HD, alongside conventional overlap-based measures when evaluating nuclear segmentation in csPWS microscopy images, where accurate nuclear delineation is essential for reliable downstream per-nucleus chromatin characterization.

## Conclusions

This study presented a new deep-learning framework, HGAT-Former, for automated nuclei segmentation of label-free csPWS microscopy, which was analyzed with complementary pixelwise, region-based, and structural supervision (loss functions). Building on our previous csPWS segmentation studies, this work extended the investigation beyond architectural development to examine how loss-function design influences nuclear-region recovery and boundary delineation. We introduced NC3, a contour-core consistency loss that generates nuclear-core, contour, and transition-band targets from existing binary masks without requiring additional manual annotation. Among the eleven loss configurations evaluated, Focal + Dice + NC3 achieved the strongest overall performance on HGAT-Former, with median IoU, Dice similarity coefficient, and Hausdorff distance values of 0.849, 0.927, and 3.139 µm, respectively, with the highest IoU of 0.92 and DSC score of 0.96. HGAT-Former also outperformed seven existing deep learning-based segmentation architectures on these metrics when trained with the same combined loss function. The weaker performance of standalone NC3 loss indicates that structural supervision performs better only when combined with pixelwise and region-based learning rather than as a standalone training loss. Together, these findings highlight the value of jointly considering network architecture and loss formulation when developing segmentation methods for csPWS microscopy. Evaluation across A549, U2OS, and HCT116 cells and BF, Σ, and SW images demonstrated variation in performance across biological samples and image types. Although incorporating NC3 improved regional overlap in most subgroups, it did not consistently yield the lowest boundary distance under every condition. These findings emphasize that accurate recovery of nuclear area does not necessarily imply accurate localization of the entire contour and support evaluating overlap and boundary agreement together.

The relevance of this work to quantitative csPWS microscopy lies in providing an automated approach to nuclear delineation that can support subsequent nucleus-specific chromatin analysis. By deriving structural supervision from existing annotations, the proposed approach incorporates additional information about nuclear organization without increasing the manual labeling requirements. However, the present segmentation results do not establish improvements in downstream biological measurements or clinical outcomes. Direct assessment of how predicted nuclear masks affect chromatin compaction and other measurements remains necessary to determine the framework’s broader scientific utility. Future work will prioritize expanding the dataset with additional annotated images representing more cell lines, biological conditions, nuclear morphologies, and challenging imaging cases. Data from independent acquisition sessions, instruments, and laboratories will be incorporated to assess robustness to biological and technical variability. Further investigations will examine adaptive loss weighting, scale-aware structural targets, and the contributions of individual architectural components, alongside computational efficiency and prediction uncertainty. Independent validation and evaluation of segmentation-induced changes in chromatin measurements in cell nuclei will help establish the reliability and generalizability of the framework for quantitative csPWS microscopy imaging research.

## Declarations Availability of code

The source code for HGAT-Former is publicly available under the MIT license on GitHub at https://github.com/GaireLaboratory/HGAT_Former (implemented in Python 3.10 and TensorFlow 2.10). The csPWS microscopy datasets generated and analyzed during the current study are not currently publicly available due to ongoing research.

## Acknowledgements

The authors thank all current and former members of the Backman Laboratory who helped in collecting the csPWS microscopy data used in this study. The authors specifically thank Dr. Ali Daneshkhah for generating the initial ground-truth annotations.

